# Automated detection of the rodent head-twitch response with TwitchNet

**DOI:** 10.64898/2026.12.23.774785

**Authors:** Muad Y. Abd El Hay, Ana Cukić, Renata Vajda, Quan Jiang, Alexander D. Maitland, Francesca Sellitti, Crystal Weber, Linda D. Simmler, Alex C. Kwan, Grant C. Glatfelter, Martha Havenith, Marieke L. Schölvinck

**Affiliations:** Ernst Strüngmann Institute (ESI) of the Max Planck Society, Frankfurt am Main, Germany; Meinig School of Biomedical Engineering, Cornell University, Ithaca, NY, USA; Institute of Modern Biology, Nanjing University, Nanjing, China; Designer Drug Research Unit, National Institute on Drug Abuse Intramural Research Program, Baltimore, MD, USA; Department of Pharmaceutical Sciences, University of Basel, Basel, Switzerland; Department of Basic Neurosciences, University of Geneva, Geneva, Switzerland; Department of Psychiatry, Weill Cornell Medicine, New York, NY, USA

**Keywords:** head-twitch response, psychedelics, rodent behaviour, automated video analysis, behavioural pharmacology, machine learning

## Abstract

The head-twitch response (HTR), used widely in rodent psychedelic research, is the standard behavioural marker of acute psychedelic-like effects associated with 5-HT2A receptor activation. Quantifying HTRs typically requires laborious manual scoring, ear- or skull-mounted magnets, or high-frame-rate video with custom-trained models. Here we present TwitchNet, a model trained on multi-lab data that detects head twitches in top-view videos with little or no retraining, enabling fast, accurate HTR quantification across labs.

---

Serotonergic psychedelics reliably increase the frequency of the rodent head-twitch response (HTR), a rapid side-to-side rotation of the head that otherwise occurs only occasionally (1–4). Across psychedelic research in rodents, the HTR has become the standard behavioural readout to confirm drug action of 5-HT2A agonists, study psychedelic mechanisms (5), predict human hallucinogenic potency (4), or distinguish hallucinogenic from non-hallucinogenic agents (6). In a systematic review of 266 psychedelic studies in behaving rodents published since 2014, 127 (48%) measured the HTR or its rat counterpart, the wet-dog shake (7). Yet manual scoring of HTRs is time-consuming. Existing automated methods often detect an ear- or skull-mounted magnet with a magnetometer (8–11). Alternatively, they rely on high-frame-rate video paired with commercial software (12) or custom-trained models that first track body keypoints (13) and then classify HTRs from their movements (14–16).

In practice, this implies that a lab must either count HTRs by hand, attach an ear-tag magnet or surgically implant a skull magnet, license commercial software, or record high-frame-rate video and train its own keypoint and classifier models. This status quo renders HTR quantification time-intensive and potentially costly. Here we present TwitchNet, a model trained on video footage from multiple labs. TwitchNet takes top-view videos recorded at 30 frames per second (the standard rate of consumer cameras and webcams) or higher, and outputs a table of detected head twitches with little or no retraining.

To train TwitchNet, we assembled 119 top-view videos from seven datasets across four labs (Glatfelter, Kwan, Simmler and ZeroNoise), containing 3,128 human-scored twitches across a wide range of frame rates, video resolutions, arenas, and compounds (Fig. 1A; Methods). We then trained TwitchNet from a pretrained video model (17). For every frame, the model outputs a score from 0 to 1 for confidence that a head twitch is under way and counts events above the default detection threshold of 0.44, a single package setting that can be lowered to make detection more sensitive. We tested TwitchNet in two ways: on held-out animals from the four training labs (‘lab in training’), or by holding out one lab entirely from training and testing on that lab (‘lab held out’; Fig. 1B). Performance against human-scored twitches was measured using event F1, the harmonic mean of precision and recall (from 0 to 1, with 1 meaning no missed twitches or extra detections; Methods). TwitchNet reached an event F1 of 0.92 with the lab in training (Fig. 1C) and 0.89 on labs it had never seen (Fig. 1D): performance held on three of the four held-out labs, while TwitchNet missed more twitches in ZeroNoise videos (event F1 0.72). Because animals also occasionally show HTRs without psychedelics, the model must remain reliable at the low twitch rates of control recordings: across all 17 control videos (75 human-scored twitches in 221 minutes), TwitchNet detected 68 twitches and made 10 extra detections (9 false positives and 1 human-missed twitch) with the lab in training (event F1 of 0.89; 0.83 with the lab held out; Methods).

**Fig. 1.**
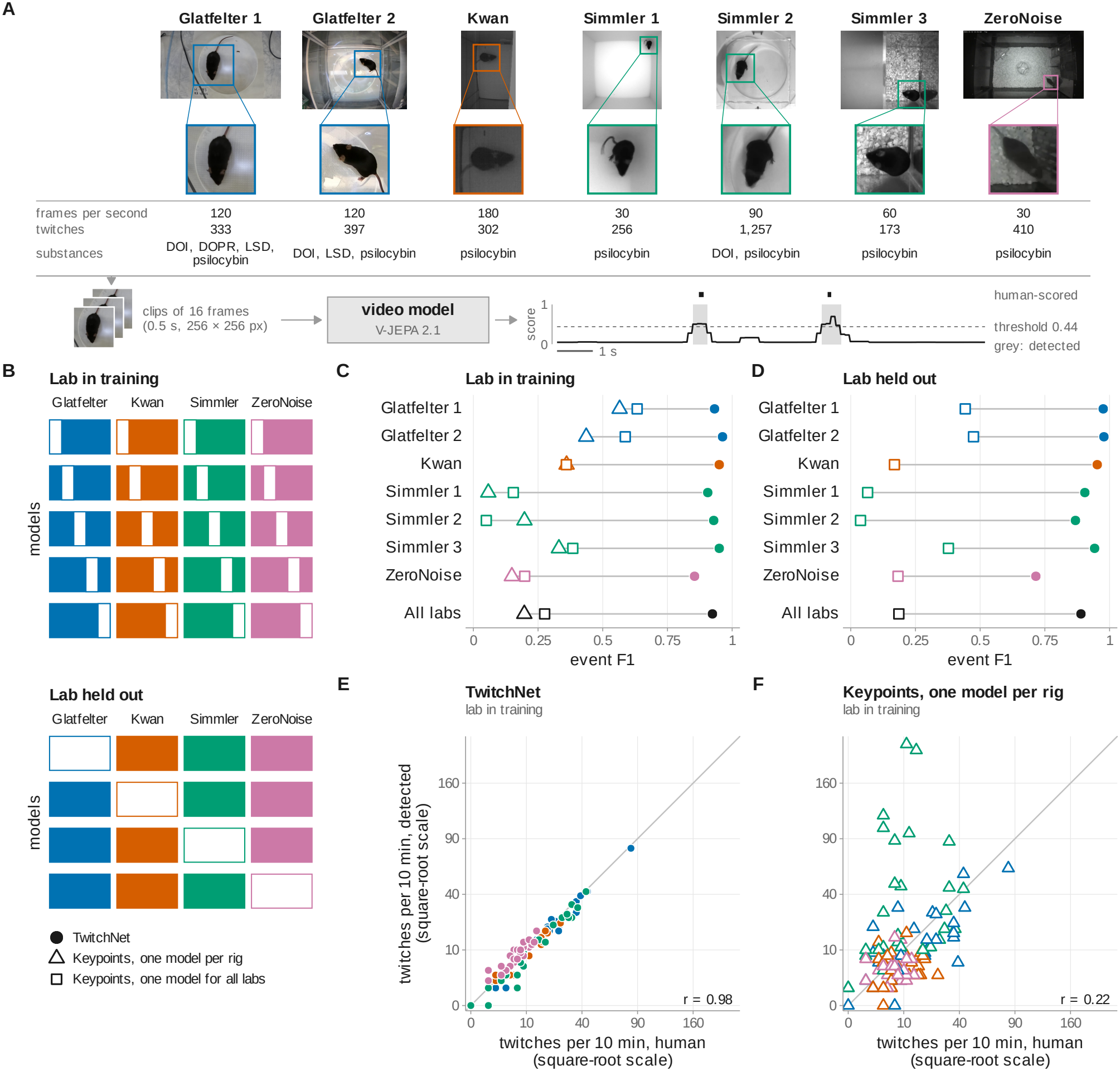
Corpus, method, and cross-lab head-twitch detection. 119 videos with 3,128 human-scored twitches across four labs (colours; black, all labs pooled); every model read the videos at 30 frames per second. Filled circles, TwitchNet; reimplemented keypoint method run as one model per rig (open triangles) or one for all labs (open squares). **(A)** Dataset frames, cropped inputs, corpus table, and 12-second score trace (black bars, human-scored twitches; grey bands, detections). **(B)** Evaluation regimes (filled, training; open, held-out test): *Lab in training* or *Lab held out*. **(C, D)** Event F1 per dataset with the lab in training (C) or held out (D). **(E, F)** Detected versus human-scored twitches across 116 ten-minute windows (diagonal, equal counts) for TwitchNet (E) and per-rig keypoint models (F).

For comparison, we reimplemented a published keypoint approach (16) on the same data (Methods). Reading the same videos at 30 frames per second, these keypoint models reached an event F1 of 0.19 to 0.28 across all labs (Fig. 1C, D). Ten-minute HTR counts from TwitchNet followed human counts closely (Pearson *r* = 0.98; Fig. 1E), whereas those from the keypoint model did not (*r* = 0.22; Fig. 1F). Even when trained separately per rig on every frame at native rates (30–180 frames per second), keypoint models performed variably across the four 30–90-frames-per-second rigs, which differed in arena and recording conditions and showed no simple rise in event F1 with frame rate. Only at 120 and 180 frames per second did their accuracy approach that of TwitchNet (Supplementary Fig. S1). This is consistent with findings reported in Maitland et al. (16) that higher frame rates (e.g. 120 frames per second) produce the most accurate and precise models when predicting HTR behaviour from keypoints.

Does a model need training data from several labs to work in a new one? To find out, we trained small models on 200 scored twitches, taken from one lab or split across three, and tested each on a lab it had not seen (Fig. 2A; Methods). Single-lab models transferred unevenly (event F1 0.30 to 0.97), whereas the three-lab mixes consistently reached 0.75 to 0.97, improving on nearly every model trained on data from Glatfelter, Kwan or Simmler alone. Models trained on ZeroNoise alone were the exception, matching or slightly exceeding the mixes, yet multi-lab sampling remains the safer choice because a lab cannot know beforehand how well its data will generalise. Multi-lab data also reduced how many of its own twitches a lab needed to reach a given event F1, most clearly when few were available (Supplementary Fig. S2A). With 560 twitches drawn equally from all seven datasets, models matched the event F1 of those trained on all available twitches (1,898 to 2,311 per fold; Supplementary Fig. S2C; Methods).

To test TwitchNet in a typical pharmacological use, we analysed a psilocybin dose-response experiment from the Kwan lab (36 mice given saline or 0.25, 0.5, 1 or 2 mg/kg psilocybin). Run at the default detection threshold without adjustment, the corresponding lab-held-out model gave per-mouse counts that correlated closely with human-scored counts (*r* = 0.99). TwitchNet’s counts reproduced the psilocybin dose-response relationship seen in the human-scored counts: fitted dose-response curves gave a maximal effect of 13.6 twitches per 10 min for TwitchNet versus 14.3 for human scoring, with a half-maximal dose between 0.5 and 1 mg/kg for both (Fig. 2B; Methods).

We next ran the released TwitchNet model, trained on all 119 videos, on three sets of unseen recordings very different from its training data, where it made just one extra detection across 221 events (Fig. 2C; Supplementary Fig. S3). Performance held up in an unfamiliar two-chamber box (Simmler lab, novel context; 30 of 36 twitches, one extra detection, event F1 0.90) and in two rats located with a bundled rat detector (Ott lab, novel species; 75 of 83 wet-dog shakes, no extra detections, event F1 0.89 across 97 events), though the model, trained only on mice, found just 2 of the 14 rat head twitches. In two mice given 5-MeO-DMT (Beyeler lab, novel substance), the unchanged model detected fewer than half of the twitches (38 of 88, event F1 0.60). Evaluating each video at the detection threshold that maximised event F1 on the other (0.12 and 0.14) recovered 64 of 88 twitches (12 extra detections, event F1 0.78). Fine-tuning on 20 scored twitches from the other video raised per-video event F1 from 0.48 to 0.71 and from 0.67 to 0.86 (Fig. 2D), and fine-tuning a model trained without ZeroNoise on 80 scored twitches per rig raised ZeroNoise event F1 from 0.72 to 0.86 (Supplementary Fig. S2B). Thus, where the unchanged model fell short on mouse videos, lowering the detection threshold or fine-tuning on a few tens of scored twitches recovered much of the lost sensitivity.

TwitchNet enables labs to score HTRs without spending hours on manual scoring or custom-training pose and classifier models. Direct detection from videos at regular frame rates and resolutions also allows scoring in home cages and over long recordings, opening up new avenues for more naturalistic experimental designs. Across held-out labs, TwitchNet reached event F1 scores of 0.88–0.98 on three of the four labs without any retraining or threshold tuning (Fig. 1D). These scores are measured against human scoring, which is itself an imperfect reference: while building the dataset, when scorers re-inspected a first round of model detections without a human label, 84% (326 of 390) proved to be genuine twitches they had missed, and initial human scoring missed at least 368 of the 3,032 twitches (12%) in the parts of the videos that it covered (Methods; Supplementary Fig. S4C). Applying a shared model helps make counts comparable across labs, though in the fourth held-out lab, ZeroNoise, the default detection threshold missed 33% of human-scored twitches (event F1 0.72; Supplementary Fig. S4B). Each lab should therefore compare TwitchNet’s detections with a few of its own human-scored videos; the package runs this check and suggests the detection threshold that fits best.

Run without adjustments, TwitchNet has clear limitations on unfamiliar set-ups: across the three sets of unseen recordings, it missed 34% of events with one extra detection, tending to underestimate counts. When a lab’s check on human-scored videos reveals such a shortfall, lowering the detection threshold and, if misses remain, fine-tuning on a few tens of scored twitches with the `twitchnet` package (Methods) take little time. Because a model trained on 560 twitches across labs performed as well as one trained on all training twitches, modest additions from new contexts, compounds or species should quickly broaden TwitchNet’s reach.

By offering an openly available alternative to manual counting, ear- or skull-mounted magnets, and lab-specific analysis pipelines, TwitchNet can turn standard top-view video into a common, practical measure of the HTR, tested across independent labs and easily adaptable to new recording conditions.

## Methods

### Video corpus

We assembled 119 top-view videos containing 3,128 human-scored head twitches from four labs: Glatfelter (30 videos, 730 twitches), Kwan (36 videos, 302 twitches), Simmler (15 videos, 1,686 twitches) and ZeroNoise (38 videos, 410 twitches; the corresponding author’s lab). Each video, or region of interest within a video, showed a single mouse filmed from above with a stationary camera. Across the corpus, videos formed seven datasets, where a dataset is defined as one lab’s recordings on a single experimental rig: two from Glatfelter, three from Simmler, and one each from Kwan and ZeroNoise. Native recording frame rates ranged from 30 to 180 frames per second; all videos were read at 30 frames per second (videos with a higher frame rate were subsampled). Mice in the corpus had received psilocybin, 2,5-dimethoxy-4-iodoamphetamine (DOI) or other psychedelics (including lysergic acid diethylamide [LSD] and 2,5-dimethoxy-4-propylamphetamine [DOPR]), or were controls. The animals, substances, doses and recording parameters for each dataset are listed in Supplementary Table S1. Five additional recordings that were never used to train the corpus models are described below under “Evaluation of TwitchNet on video unlike its training data” (Supplementary Table S1). These recordings comprise one video of a psilocybin-treated mouse in an unfamiliar two-chamber arena from a corpus lab (Simmler lab) and four videos from two labs outside the corpus: two of rats given psilocybin or 25CN-NBOH (Ott lab) and two of mice given 5-methoxy-*N*,*N*-dimethyltryptamine (5-MeO-DMT; Beyeler lab).

### Animal experiments

No new animal experiments were conducted for this study; all videos were recorded in earlier or separate experiments by the six contributing labs. Experiments from the ZeroNoise lab were approved by the Regierungspräsidium Darmstadt (licence V 54 - 19 c 18 – F 149/2005). Procedures were approved by the Cantonal Veterinary Office Basel-Stadt or the animal welfare committee of the Canton of Geneva, in accordance with Swiss law (Simmler lab). Experiments from the Kwan lab were approved by the institutional animal care and use committee of Yale University (18), and those from the Glatfelter lab were approved as stated in Maitland et al. (16). In the Ott lab, all experimental procedures were performed according to German guidelines on animal welfare and approved by local authorities (licence number G0011/22). In the Beyeler lab, animal maintenance, treatments and experimental procedures were conducted according to French governmental regulations, and approved by the ethical committee and the Ministry of Education, Research and Innovation in accordance with the guidelines of the European Communities Council Directives.

### Labels and label verification

Across the entire corpus, three scorers (Ana Cukić, Renata Vajda and Muad Y. Abd El Hay) marked each head twitch as a frame interval defined by its first and last frame. For the videos from the Glatfelter, Kwan and Simmler labs, which had originally been scored as single time points, these timestamps were used to locate each head twitch before the scorers marked its start and end frames. Timestamps at which the scorers saw no head twitch were left unlabelled. Frames that a scorer marked as uncertain (17 s across the 42.7 h of scored video) were treated as “unknown” frames and were excluded from both training and evaluation, so that any human-scored event or model detection falling within them counted neither as correct nor as an error.

To identify head twitches lacking a frame-by-frame label, we ran cross-validation models of TwitchNet (Simmler videos) or of an earlier version of TwitchNet (Glatfelter, Kwan and ZeroNoise videos) on held-out videos and extracted detections lacking a human label as short clips for review by a human scorer. Of these 471 detections, 214 of 253 in the Glatfelter, Kwan and ZeroNoise videos and 188 of 218 in the Simmler videos were confirmed as genuine head twitches and added to the labels, whereas uncertain events were masked as unknown frames. Only detections from these TwitchNet models were audited in this way; unlabelled detections from the keypoint models were not reviewed. Nine recordings had originally been scored only in part: four Simmler recordings up to minute 45 of 91 (none of the 471 detections above came from their second halves), two Kwan recordings for the first 4.1 of 6.8 min, and three ZeroNoise recordings for less than the first minute of 15 min. We scored the remaining parts of these nine recordings with the aid of the models’ detections, so the labels there contain only head twitches detected by a model and confirmed by a scorer; excluding those parts changed the overall event F1 across all labs by less than 0.002, whether the test lab was included in training or held out. To count head twitches that the human scorers had missed in this first round (Supplementary Fig. S4C), we excluded 81 of the 471 detections: 34 lay in parts of the Kwan and ZeroNoise recordings that had not been scored, and 47 matched a time point in the original score sheet from the Glatfelter or Simmler lab that had not entered our frame-by-frame labels. Of the remaining 390 detections, 326 were confirmed as genuine head twitches that the scorers had missed. We added all confirmed first-round detections to the labels and reviewed those still unlabelled, confirming 33 of 75 from cross-validation models (Glatfelter, Kwan and ZeroNoise videos) and 12 of 212 from the model trained without Simmler data (Simmler videos). One confirmed first-round detection belonged to an already labelled twitch, and two newly confirmed ones lay in unscored parts. Excluding those three, the scorers missed at least 368 of 3,032 head twitches in scored parts (12%), as any missed by both scorers and models went uncounted. The other 96 of 3,128 twitches lay in unscored parts. All models, including the keypoint models, were trained on 2,832 of the 3,128 head twitches in the corpus; the remaining 296, identified during label checks conducted after training, were included only in the reference labels, so that all event F1 scores are computed against the full set of 3,128 head twitches.

### TwitchNet pipeline and training

TwitchNet processes a top-view video in three steps (Fig. 1A). First, an object detector locates the mouse in each frame and crops a square window around it. Second, a video classification network scores overlapping half-second clips of the cropped video for the probability of a head twitch. Third, the frame-by-frame probabilities are thresholded to form a list of discrete head-twitch events with start and end times.

To locate the mouse, we trained a small object detector (1.13 *×* 10^6^ parameters) based on CenterNet (19) with a MobileNetV3-Small backbone (20), and ran it with ONNX Runtime (21). The detector was trained on 5,497 frames: 4,834 from the SuperAnimal-TopViewMouse-5K dataset (22) and 663 from our own recordings and the head-twitch videos (the latter boxed automatically). In each frame, the mouse position was taken as the centre of the detected body box whenever the detection score reached at least 0.3, and carried forward from the last valid frame otherwise. This trajectory was smoothed with an 11-frame rolling mean at the video’s native frame rate. We then cut a square of constant side length (1.3*×* the 90th percentile of the longer side of the body box across the video) around the smoothed centre in every frame and resized it to 256 *×* 256 pixels. For rat videos, the package also provides a rat detector with the same architecture, trained by the same procedure exclusively on 2,536 publicly available rat images. These come from four CC BY 4.0 datasets (https://doi.org/10.5281/zenodo.25332041, 1,061 images; https://doi.org/10.5281/zenodo.15733720 and https://doi.org/10.5281/zenodo.15738099, 782 images together; RP-5.7K, https://github.com/LeHan-ZJU/RP-5.7K, 693 images), with body and head boxes derived from the published keypoints and from the images.

From the cropped video, we took 16-frame RGB clips at 30 frames per second (0.53 s, 256 × 256 pixels), normalised by the ImageNet mean and standard deviation, and classified them with a V-JEPA 2.1 ViT-L video transformer backbone (17, 23) followed by an attention-pooling classification head (24). In the head, learnable queries attend to the features of the backbone through a two-layer transformer decoder, followed by layer normalisation and a linear layer outputting scores for two classes (head twitch and background). To score a recording, 16-frame clips were evaluated every 4 frames at 30 frames per second. Each clip’s softmax twitch probability was assigned to its 16 frames, and each frame’s score was the mean probability across the four overlapping clips covering that frame.

Frame scores were converted into discrete head-twitch events by keeping contiguous runs of 2 to 20 frames above a detection threshold (0.44 by default for TwitchNet, chosen by five-fold cross-validation on the training corpus) and merging surviving runs separated by 3 frames or fewer. A run still open at the last frame of a video was discarded, and a head twitch in the first or last half second of a video can be missed.

During training, the first 12 of the 24 backbone transformer blocks were frozen and the last 12 blocks and the head were updated. Each 16-frame training clip took the label of its centre frame, excluding clips centred on unknown frames. The training set contained every positive clip whose centre frame fell within a human-scored head twitch, together with three times as many background clips drawn at random from the non-twitch frames of the same training videos, without reweighting by lab. Clips were augmented with TrivialAugmentWide (25) (one random transform per clip, applied across all 16 frames), mixup (26) and label smoothing (27). Models were trained for 10 epochs with AdamW (28) using an adapted version of the FERAL fine-tuning recipe (24), and the weights at the end of epoch 10 were always evaluated, without early stopping or checkpoint selection. Table 1 lists the architecture and training settings. Supplementary Table S2 lists, for every experiment, the training set, the test set and the detection threshold.

**Table 1.** Architecture and training settings of TwitchNet.

| Setting | Value |
|---|---|
| Learning rate, backbone | 3 × 10<sup>−5</sup> |
| Learning rate, head | 1 × 10<sup>−3</sup> |
| Batch size | 8 |
| Mixup *α* | 0.2 |
| Dropout before linear layer | none |
| Gradient-norm clipping | 25 |
| Backbone checkpoint | vjepa2_1_vitl_dist_vitG_384 |
| Backbone blocks | 12 frozen, 12 trained |
| Embedding dimension, tubelet size | 1,024, 2 |
| Decoder layers, heads, FFN dim. | 2, 8, 2,048 |
| Decoder activation, dropout | GELU, 0.1 |
| Clip | 16 frames, 256 × 256 pixels, 30 fps |
| Background : twitch clips | 3 : 1 |
| Class weight in the loss | $\sqrt{n_{\max}/n_{\text{class}}}$ |
| Augmentation | TrivialAugmentWide |
| Label smoothing | 0.1 |
| Optimiser, weight decay | AdamW, 0.1 |
| Schedule | 20% warm-up, cosine decay |
| Epochs | 10 |
| Precision, random seed | 16-bit, 42 |

### Evaluation

In Fig. 1, we tested TwitchNet in two regimes (Fig. 1B), using the default detection threshold of 0.44 for every TwitchNet model. With the lab in training, we used five-fold cross-validation at the animal level: each fold held out one fifth of the animals from every lab, keeping all videos of an animal in the same fold, and each video was scored by the model that never saw that animal (1,898–2,311 training twitches per fold). With the lab held out, we trained four models, each holding out one lab and training on all videos of the other three labs. The publicly released TwitchNet model (`mouse-v2`) was trained with the released settings on all 119 videos.

A predicted event counted as a true positive (TP) if it overlapped a human-scored head twitch in time or if the midpoints of the predicted and human-scored intervals lay within 5 frames of each other (at 30 frames per second). Matching was greedy and one-to-one, so each human-scored twitch matched at most one prediction; unmatched predictions were false positives (FP) and unmatched human annotations were false negatives (FN). To compute precision (TP*/*(TP + FP)), recall (TP*/*(TP + FN)) and their harmonic mean (event F1), we summed TP, FP and FN counts across all test videos of a dataset, lab or test set before computing the ratios, rather than averaging per-video metrics. Across all experiments, variability is reported as the full range across folds or random draws, except in the dose-response analysis, where Fig. 2B shows means with s.e.m. and fitted parameters are reported with 95% ranges or intervals. Null-hypothesis significance tests were performed only in the dose-response analysis.

**Fig. 2.**
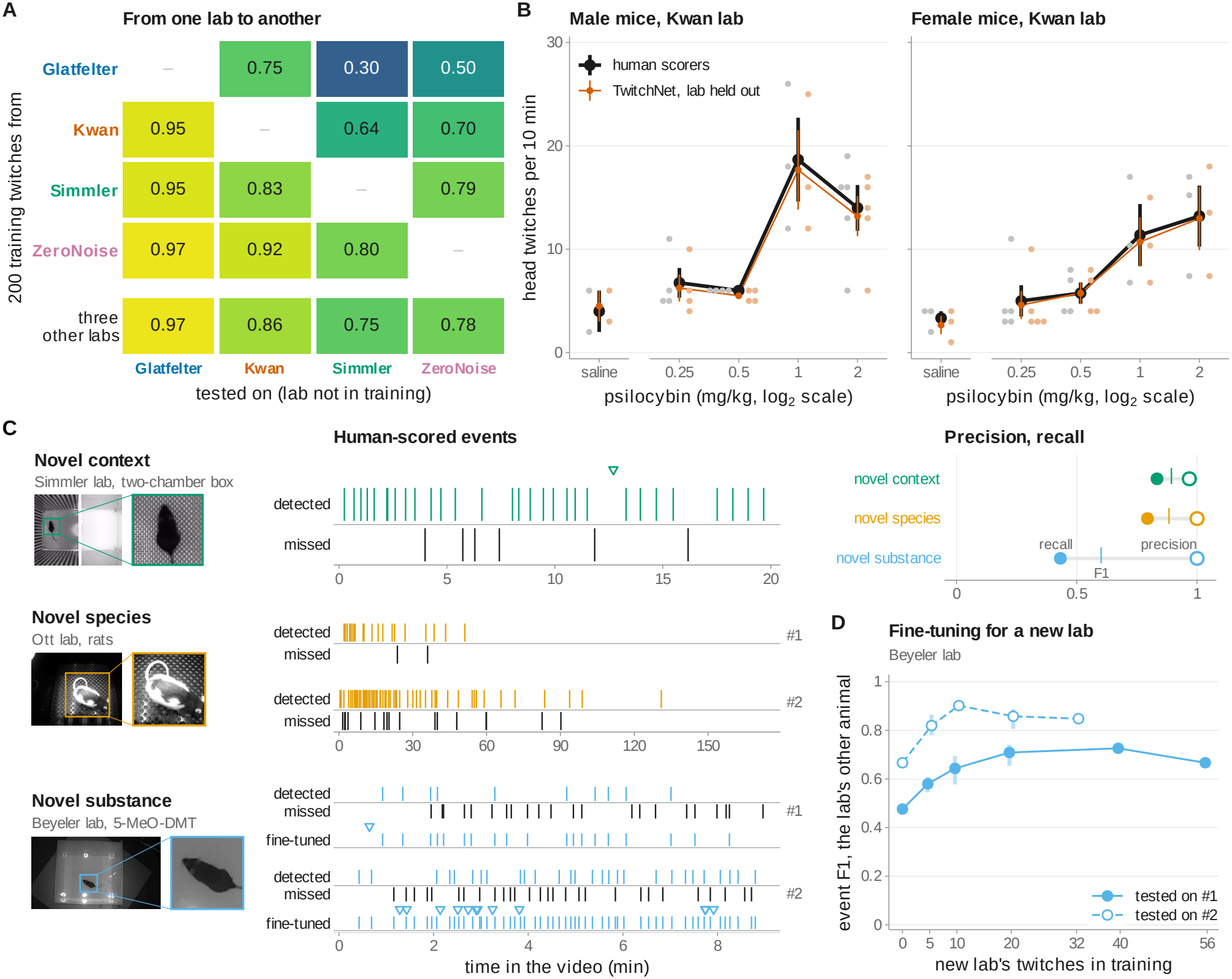
Cross-lab transfer, a held-out lab’s dose responses and generalisation to unseen conditions. A and B test held-out labs; lab colours match Fig. 1. **(A)** Cross-lab event F1 (colour scale) for models trained on 200 twitches from one lab (rows) or three labs (bottom) and tested on a held-out lab (columns; two draws pooled). **(B)** Psilocybin dose response in Kwan lab mice (Fig. 1A) for human-scored counts and TwitchNet trained without this lab (Fig. 1D): means with s.e.m. (large points, bars; lines join psilocybin means; narrow orange overlaid on wide dark) and single mice (small points, human-scored left, TwitchNet right). **(C)** TwitchNet on three unseen sources: frame, crop, event raster (upward coloured ticks, detected; downward black ticks, missed; triangles, extra detections; third Beyeler line, after fine-tuning in D), precision (open circle), recall (filled circle), and event F1 (vertical bar). **(D)** Event F1 on Beyeler video #1 (solid, filled points) and #2 (dashed, open points) after fine-tuning on twitches from the other video (three draws pooled; bars, draw range).

To compare twitch counts over fixed time intervals across recordings of different lengths (6 to 91 scored minutes), we split each recording into consecutive 10-minute windows from the start of the scored video, dropped any incomplete window at the end and assigned each twitch to the window containing its first frame. To give each lab equal weight, we drew 29 windows per lab at random (116 windows in total, from 102 recordings), with recordings within each lab taking turns to contribute one window per round, and measured agreement between detected and human-scored counts with the Pearson correlation coefficient (*r*; Fig. 1E,F and Supplementary Fig. S4A).

To evaluate performance at the low twitch rates of control animals, we combined counts at the default detection threshold of 0.44 across all 17 control recordings in the corpus (8 Glatfelter, 5 Kwan and 4 ZeroNoise; 75 human-scored head twitches in 221 scored minutes). TwitchNet detected 68 of the 75 twitches and made 10 extra detections with the lab in training (event F1 0.89), and detected 56 with 4 extra detections with the lab held out (event F1 0.83). Video reinspection of all extra detections showed 9 false positives and 1 human-missed twitch with the lab in training, and 3 false positives alongside the same missed twitch when held out; reported counts and F1 values were left unchanged.

### Comparison with a reimplemented keypoint method

The published keypoint-based method for counting head twitches tracks body parts with DeepLabCut (13), computes movement features from the keypoint trajectories in SimBA (14) and classifies each frame with a random forest (16). We reimplemented this approach on our corpus and compared it with TwitchNet on the same 30-frames-per-second frames and the same animal-level splits (Fig. 1C– F and Supplementary Fig. S1). We did not use the model files released by Maitland et al. (16) (a DeepLabCut pose model and a SimBA classifier trained on one testing chamber at 50% resolution and 120 frames per second), because they were trained for one chamber and one frame rate and every keypoint model in our comparison had to be trained on our own keypoints and on the same animal-level splits as TwitchNet. Instead of training a separate DeepLabCut model per rig, we predicted a 27-keypoint skeleton across all rigs with supervised ResNet-50 heatmap models in Lightning Pose (29) (pretrained on AP-10K (30) and trained on up to 5,404 labelled frames from SuperAnimal-TopViewMouse-5K (22), our ZeroNoise rig and recordings from external labs). From the 27 keypoints, we took the 13 body parts nearest to the published set (nose, eyes, ears, skull top, three spine points, tail base and three tail points) and computed the 32 features per frame of the published pipeline, recomputed from SimBA’s source code (version 5.2.2). Because camera calibration in millimetres per pixel was unavailable for external labs, displacements in each video were normalised by the animal’s median nose-to-tail-base body length.

Random forests (scikit-learn (31), 2,000 trees, default parameters) were trained on all scored frames of the training videos. We tested two versions of the classifier: “one keypoint model per rig”, where a separate random forest was trained and tested within each of the seven datasets across the cross-validation folds, and “one keypoint model for all labs”, where a single random forest was trained across all datasets, both with the lab in training and with the lab held out. Because a per-rig model is trained within a single rig, only “one keypoint model for all labs” could be tested with the lab held out. Frame probabilities were smoothed with a centred moving average (1, 3 or 5 frames) and converted into events using TwitchNet’s event and matching rules. For each keypoint model, we chose the smoothing window and probability threshold that maximised event F1 on the other folds, or, with the lab held out, on the other three labs, and never on the model’s own test videos.

As a control matching how the published method is normally run, we also trained and tested “one keypoint model per rig” on every camera frame at each dataset’s native frame rate of 30 to 180 frames per second (Supplementary Fig. S1C,F). At 120 frames per second, this control reached an event F1 of 0.96 on our 20 Glatfelter 2 videos (same lab as the published validation), close to the published 0.955 at 50% resolution (16). At 30 frames per second, with our pose model reading every frame at 512 *×* 512 pixels, the per-rig model reached 0.57 on Glatfelter 1 and 0.44 on Glatfelter 2, versus 0.59, 0.36 and 0.26 reported at 50%, 25% and 12.5% resolution (other-fold thresholds, versus best on their test videos) (16). Our reimplementation thus agrees with the published results at both frame rates.

### Experiments varying the number and source of training twitches

To test how performance depends on how many twitches a model is trained on and which labs they come from (Fig. 2A and Supplementary Fig. S2A,C; Supplementary Table S2), we drew subsets of twitches from the training videos of the cross-validation folds while keeping the videos intact. Within each dataset or lab, training animals were ordered at random and twitches were drawn in turn across animals, with larger subsets containing the smaller ones. Twitches that were not drawn were masked (with 3 frames on either side), so that they never served as background, and background clips were drawn at the 3:1 ratio from the remaining non-twitch frames.

To compare one training lab against three at a fixed budget of 200 twitches (Fig. 2A), we drew 200 twitches either from a single lab or across three labs (67, 67 and 66 twitches; two random draws of animals per condition, with detections combined) and tested each model on a lab excluded from training. To ask how many twitches are needed across all labs, we drew 2 to 80 twitches from each of the seven datasets (14 to 560 twitches in total; Supplementary Fig. S2C) and compared these models with the five cross-validation models of Fig. 1C, each trained on all twitches of its training animals (1,898 to 2,311 per fold). To compare a mixture of datasets against a single dataset at the same total budget (Supplementary Fig. S2A), we trained models on twitches drawn from one dataset alone in the same animal order and tested them on the held-out animals of that dataset. The twitches that a dataset contributed to the seven-dataset mixture were therefore among those used when it was trained alone, and each curve ends where a fold ran out of twitches.

In all of these experiments except Fig. 2A, each model was evaluated at the threshold that maximised event F1 on the other folds, without using its own test animals. In Supplementary Fig. S2C, this cross-fold threshold selection yielded a lower event F1 on ZeroNoise for the models trained on all twitches (0.81) than for those trained on 560 twitches (0.85), because the thresholds selected on the other folds were lower (0.36–0.42 versus 0.48–0.50) and produced more extra detections on ZeroNoise (162 versus 87); at the threshold optimal for ZeroNoise itself, both sets of models reached an event F1 of 0.90. In Fig. 2A, where the best threshold of a 200-twitch model varied widely across unseen labs (0.36 to 0.88 across the 32 models), each model was evaluated at the threshold maximising event F1 on the tested lab, giving an upper bound that separates the learned representation from threshold calibration.

### Dose-response analysis

In the Kwan lab, 36 mice (18 male, 18 female; one video each) received saline or 0.25, 0.5, 1 or 2 mg/kg psilocybin (*n* = 5, 9, 8, 6, 8, respectively); twitches were counted in the first 10 min, scaling four shorter videos (5.9–6.8 min) to 10 min. Detections used the model of Fig. 1D (trained on all videos of the other three labs) at the default detection threshold of 0.44, without tuning. Kruskal-Wallis tests across groups gave *P* = 0.0002 (human-scored) and *P* = 0.0001 (model). Using least squares in SciPy on individual mice, we separately fitted human-scored and model counts to a Hill equation with baseline,

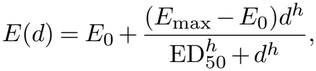

with dose *d* (0 for saline) and four free parameters fitted within bounds: saline count *E*_0_ (0–40 twitches per 10 min), upper plateau *E*_max_ (0–80 twitches per 10 min), half-maximal dose ED_50_ (0.05–8 mg/kg) and slope *h* (0.3– 30). The 95% ranges comprised all parameter values whose best fit was not significantly worse than the overall best fit (*F* criterion on residual sums of squares). Fits gave *E*_max_ of 14.3 (95% range 12.2–16.5) twitches per 10 min for human-scored counts and 13.6 (11.8–15.8) for the model. Because mean counts jump between 0.5 and 1 mg/kg, the design brackets ED_50_ between 0.5 and 1 mg/kg (95% range 0.51– 0.96 mg/kg for both) without resolving a single value or fixing *h*. Resampling mice with replacement within doses (2,000 draws, keeping paired counts together and refitting both curves) gave a model-minus-human *E*_max_ difference of *−*0.7 twitches per 10 min (95% interval *−*1.8 to 0.6) and a model-to-human ED_50_ ratio of 1.00 (95% interval 0.82– 1.20). A secondary extra sum-of-squares *F* test of one common versus separate curves gave *F* (4, 64) = 0.08 (*P* = 0.99), though it treats paired counts as independent.

### Evaluation of TwitchNet on video unlike its training data

We ran TwitchNet (`mouse-v2`) unchanged at its default detection threshold of 0.44 on three sets of top-view recordings unlike its training corpus (Fig. 2C and Supplementary Fig. S3), and inspected the peak frame score and clip probability reached during each human-scored event.

In the “novel context” test (Simmler lab), one unseen psilocybin-treated mouse moved freely in a two-chamber place-preference box (one chamber with striped walls and a grid floor, one white chamber) absent from the training corpus. Human annotations had been recorded by the Simmler lab in BORIS (32) before TwitchNet existed, as a single time point per twitch (36 twitches), and each time point was evaluated as a 5-frame interval centred on that frame. The video (20.2 min, recorded at 90 frames per second and read at 30 frames per second) was scored directly with the public `twitchnet` package (version 1.0.0), whose detector selected a constant square crop of 148 *×* 148 pixels.

In the “novel species” test (Ott lab, an external lab not in the training corpus), two videos showed rats in an operant box: one given psilocybin (video #1) and one given 25CN-NBOH (video #2). Human scorers marked every wet-dog shake and head twitch as a frame interval with the model’s detections visible during annotation (83 wet-dog shakes and 14 head twitches across the two videos), and wet-dog shakes and head twitches were combined as a single event class for evaluation. Video #1 (54.6 min) was recorded at 66 frames per second and read at 33 frames per second; video #2 (177.2 min) was recorded at 60 frames per second and read at 30 frames per second. Because the bundled mouse detector does not detect rats, we located each rat with the package’s rat detector, from whose boxes the standard cropping rule selected constant square crops of 619 *×* 619 pixels in video #1 and 661 *×* 661 pixels in video #2, resized to 256 *×* 256 pixels.

In the “novel substance” test (Beyeler lab, not in the training corpus), two videos showed mice given 5-MeO-DMT (video #1, female; video #2, male). Human scorers marked every head twitch as a frame interval and a second scorer reviewed both videos in full, yielding 32 head twitches in video #1 and 56 in video #2 (88 in total). In video #1 only (and not in video #2 or any video of the corpus), we enabled the package’s optional motion gate, based on median-background subtraction, to prevent the detector from settling on stationary mouse-sized objects in the arena. Video #1 (9.2 min, 30 frames per second) was cropped to a constant square of 103 *×* 103 pixels, and video #2 (8.8 min, recorded at 60 frames per second and read at 30 frames per second) to 257 *×* 257 pixels. In addition to the default detection threshold of 0.44, each Beyeler video was evaluated at the threshold that maximised event F1 of the unchanged model on the other video: 0.12 for video #1 (18 of 32 head twitches, 2 extra detections) and 0.14 for video #2 (46 of 56, 10 extra), yielding 64 of 88 head twitches pooled (12 extra detections, precision 0.84, recall 0.73, event F1 0.78).

### Fine-tuning for a new lab

To test how TwitchNet adapts to an unseen lab and substance when fine-tuned on a few head twitches (Fig. 2D), we started from the released `mouse-v2` weights and trained for 10 epochs with the released settings on one of the two Beyeler 5-MeO-DMT videos while testing on the entire other video, in both directions. We trained on 5, 10, 20 or 40 head twitches drawn at random from the training video (three nested draws per size; 40 only when training on video #2, which had 56 twitches, whereas video #1 had 32) or on all twitches of the training video (23 fine-tuned models in total). Unselected twitches in the training video were masked as unknown during training so that they were never sampled as background. Because fine-tuning on a small sample shifts the model’s scores away from 0.44, each fine-tuned model set its threshold on its own training video: after ignoring frames within 15 frames (0.5 s) of any unselected twitch, we chose the threshold that maximised event F1 on the training video and applied it to the test video. Zero training twitches corresponded to untuned TwitchNet at 0.44, and detections were combined across the three random draws at each budget. For each Beyeler video, the third line of Fig. 2C shows the 20-twitch model with the median event F1 of the three draws.

We ran the same fine-tuning workflow across the four labs of our corpus (Supplementary Fig. S2B). For each lab, we took the model trained without that lab (“lab held out”), fine-tuned it on 5, 10, 20, 40 or 80 head twitches per dataset (rig) of that lab, and tested it on the held-out animals of that lab in each of the five cross-validation folds (100 models). To mimic how a lab annotates new recordings, training videos for each rig were taken from the start in random animal order until the target twitch count was reached, and all frames after the last selected twitch in the final video were masked as unknown. Each model’s threshold was chosen on the scored portions of its own fine-tuning videos.

### Software, hardware and availability

Models were trained and evaluated in Python with PyTorch (33) using 16-bit mixed precision on NVIDIA RTX PRO 6000 Blackwell, A100 (GWDG cluster) and Tesla V100 GPUs (typically 3– 4 h per model on one RTX PRO 6000 Blackwell GPU and 14–18 h on one V100; fine-tuning runs took 5–8 min on one A100). With the released package and model, processing a 15 min video (1,920 *×* 1,080 pixels, 30 frames per second) to the table of detected head twitches took 5.0 min on one RTX PRO 6000 Blackwell GPU, three times faster than real time (3.5 min on the CPU to locate and crop the mouse and 1.5 min on the GPU to score the clips). Data tables were processed with NumPy and pandas, and figures were plotted in R with ggplot2 (34).

The open-source `twitchnet` Python package is released under the MIT licence at https://github.com/hummuscience/twitchnet; given a top-view video, it detects the mouse, scores the frames and outputs a comma-separated table of detected head twitches (start and end frames, times in seconds and scores), and can evaluate detections against human-scored labels, suggest a threshold and fine-tune the model. The pretrained model weights (`mouse-v2`) are hosted on Hugging Face under the CC BY-NC 4.0 licence at https://huggingface.co/hummuscience/htr-mouse-v2, and the bundled mouse detector inherits the academic, non-commercial use restrictions of the SuperAnimal-TopViewMouse-5K dataset. The videos and human-scored labels are available from the corresponding author upon reasonable request.

## ACKNOWLEDGEMENTS

We thank Clara Liao for collecting and analysing the Kwan lab videos, Jasmine Butler and Anna Beyeler (Neurocentre Magendie, INSERM, Bordeaux) for providing the two videos of mice administered 5-MeO-DMT (20 mg/kg), and Torben Ott, Eric Lonergan and Dariya Kassybayeva (Humboldt University of Berlin and Bernstein Center for Computational Neuroscience Berlin) for providing the rat videos. This work was funded by the Max Planck Society, the Swiss National Science Foundation (SNSF; Grant No. TMSGI3_211261 to L.D.S.), the National Institute on Drug Abuse Intramural Research Program (grant number DA-000522-17 to Michael H. Baumann) and the National Institute of Mental Health (research grant R01MH121848 to A.C.K.). A.D.M. is supported by funding under T32GM149363. Clara Liao was supported by training grant T32NS041228 from the National Institute of Neurological Disorders and Stroke.

## AUTHOR CONTRIBUTIONS

M.Y.A. conceived and designed the study, assembled the video corpus, developed the software, trained and evaluated the models, analysed the data, scored head twitches, checked labels and wrote the manuscript, with the input of all other authors. A.C. and R.V. scored head twitches, and A.C. also reviewed model detections during the label checks. Q.J. and A.C.K. provided videos and their corresponding head-twitch scores. A.D.M. and G.C.G., and F.S., C.W. and L.D.S. performed experiments and head-twitch scoring. G.C.G. and A.D.M. critically reviewed the final draft of the manuscript. M.L.S. and M.H. supervised the project. All authors reviewed the manuscript.

## Supplementary Information

**Fig. S1.**
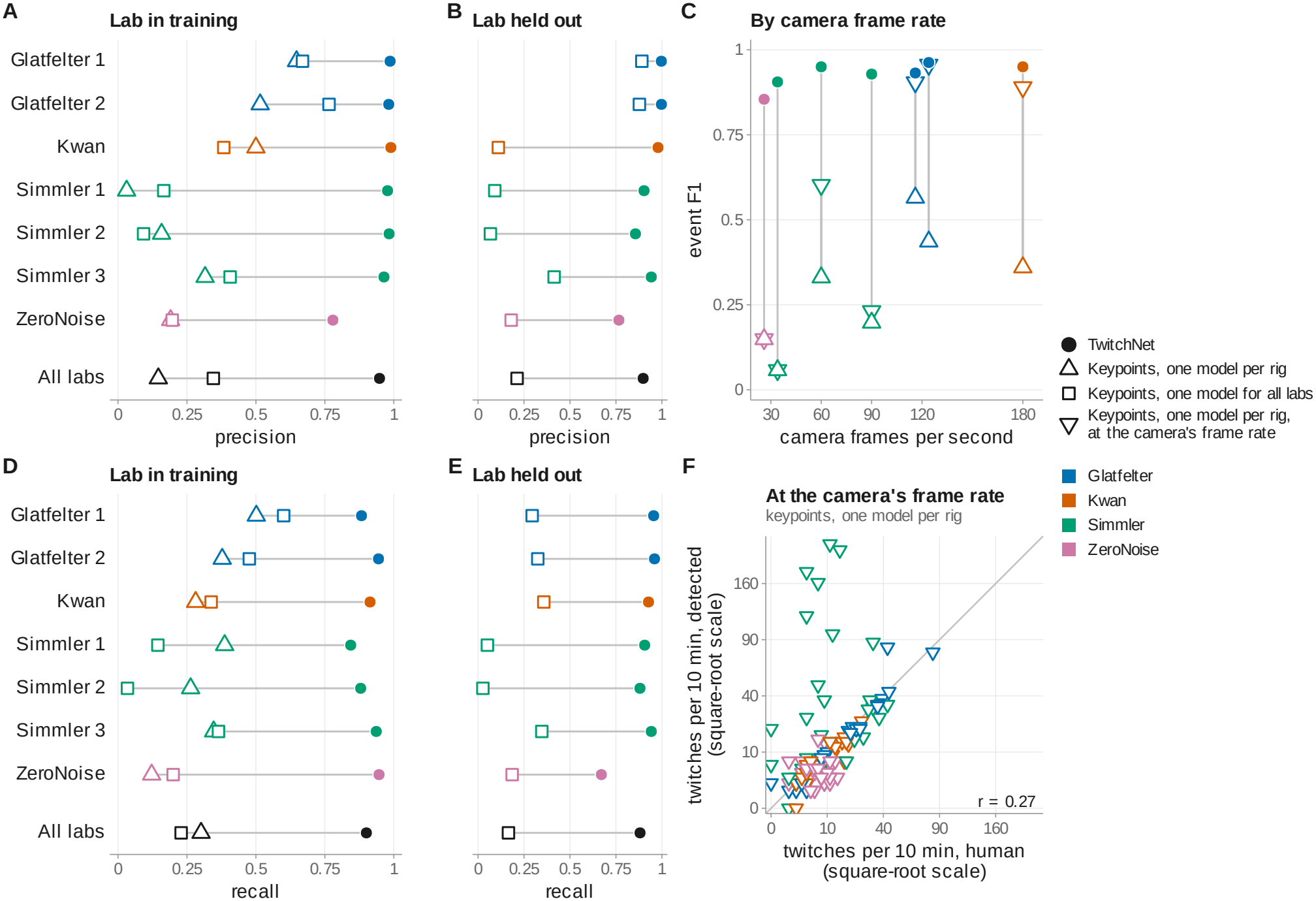
Comparison with the reimplemented keypoint method across precision, recall and camera frame rate. Comparison of TwitchNet (filled circles) and keypoint models (open symbols; SimBA features and a random-forest classifier trained on our keypoints, as in Fig. 1). Open triangles denote one keypoint model per recording rig and open squares one keypoint model for all labs, both trained and evaluated at 30 frames per second, as TwitchNet is (the models of Fig. 1); inverted triangles denote one keypoint model per rig trained and evaluated on every frame at the native camera frame rate (30 to 180 frames per second), as the method is normally used. Colours indicate labs; black indicates all labs combined. **(A, B)** Precision per dataset with the lab in training (A) and with the lab held out (B), corresponding to the event F1 values in Fig. 1C, D. Across all labs, precision is 0.95 for TwitchNet, 0.15 for one keypoint model per rig and 0.35 for one keypoint model for all labs with the lab in training, and 0.90 versus 0.21 with the lab held out. **(C)** Event F1 across the seven datasets plotted against native camera frame rate with the lab in training, for TwitchNet and for one keypoint model per rig at 30 frames per second or at the native frame rate. At the native frame rate, one keypoint model per rig achieves F1 values of 0.89 to 0.96 on the three datasets recorded at 120 or 180 frames per second (TwitchNet: 0.93 to 0.96), 0.60 at 60 frames per second (TwitchNet: 0.95), 0.23 at 90 frames per second (TwitchNet: 0.93), and 0.06 and 0.15 at 30 frames per second (TwitchNet: 0.91 and 0.85). Reading 30 frames per second instead reduces F1 from 0.90 to 0.57 and from 0.96 to 0.44 on the two Glatfelter datasets (120 frames per second), from 0.89 to 0.36 on Kwan (180 frames per second), from 0.60 to 0.33 on Simmler (60 frames per second) and from 0.23 to 0.20 on Simmler (90 frames per second). On the 20 Glatfelter 2 videos (120 frames per second; right-hand blue group), the per-rig keypoint model at the native frame rate reaches F1 0.96, close to the published value. **(D, E)** Recall per dataset, formatted as in A and B. Across all labs, recall is 0.90, 0.30 and 0.23 with the lab in training, and 0.88 versus 0.17 with the lab held out. Holding out ZeroNoise reduces recall on that lab (from 0.95 to 0.67 for TwitchNet). **(F)** Detected versus human-scored twitches per 10 minutes with the lab in training for one keypoint model per rig at the native camera frame rate, on the windows of Fig. 1E, F. Pearson r across the 116 windows is 0.27 (Glatfelter, 0.93; Kwan, 0.91; Simmler, 0.00; ZeroNoise, -0.01), compared with 0.22 when the same models read 30 frames per second (Fig. 1F; Glatfelter, 0.76; Kwan, 0.12; Simmler, 0.05; ZeroNoise, -0.01). Thresholds were set as in Fig. 1: TwitchNet was evaluated at its default detection threshold of 0.44, whereas each keypoint model was evaluated at a threshold and moving average (1, 3 or 5 frames) selected without access to its test videos.

**Fig. S2.**
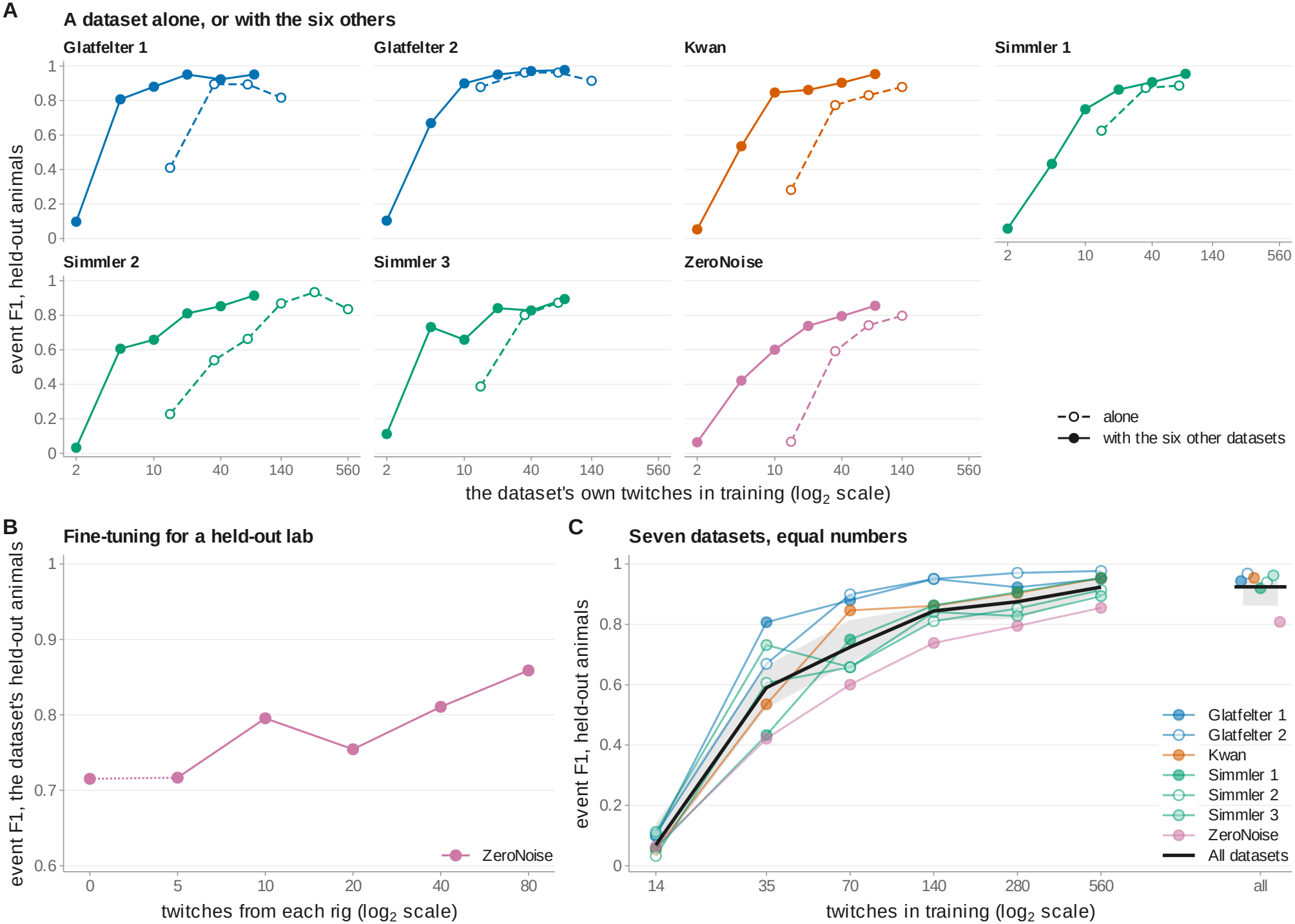
Contribution of a dataset’s or lab’s own training twitches and event F1 scaling with training twitches across datasets. Event F1 on held-out animals across the datasets of Fig. 1A. Colours indicate labs. **(A)** Models trained on a single dataset alone versus combined with the other six datasets. Each panel shows one dataset, plotted against the number of that dataset’s own twitches in training. Dashed lines with open points show models trained on that dataset alone (14 to 560 twitches; 124 models); solid lines with filled points show the multi-dataset models of C, in which each dataset contributed one-seventh of the training twitches (2 to 80 of its own, a subset of those at the same total budget when trained alone; Methods). Each curve ends at the largest number of twitches available across every evaluated fold of that dataset (Methods). With 10 of its own twitches in a 70-twitch multi-dataset mix, per-dataset F1 reaches 0.60 to 0.90, versus 0.07 to 0.88 with 14 twitches from that dataset alone (higher in the mix for all seven datasets; median difference, 0.43). With 40 of its own twitches among 280 versus 70 alone, F1 is 0.79 to 0.97 versus 0.66 to 0.96 (higher in the mix for six of the seven; median difference, 0.03). **(B)** Fine-tuning for a held-out lab across the four labs of the training corpus. For each lab, the model trained without that lab (Fig. 1D) was fine-tuned with the released training settings on 5, 10, 20, 40 or 80 twitches per rig of that lab and tested on that lab’s held-out animals in each of the five folds of Fig. 1B (Methods). Here 0 denotes the untuned model at the 0.44 threshold; each fine-tuned model was evaluated at the threshold maximising F1 on the scored portions of its own training videos (Methods). Points pool detections across the five folds. Shown are datasets on which the untuned model has an F1 below 0.85, namely ZeroNoise alone (0.72 at 0; 0.72, 0.80, 0.75, 0.81 and 0.86 with 5, 10, 20, 40 and 80 twitches). The other six datasets start at 0.87 to 0.98 and reach 0.90 to 0.95 with 80 twitches per rig (Glatfelter 1, 0.98 and 0.92; Glatfelter 2, 0.98 and 0.93; Kwan, 0.95 and 0.95; Simmler 1, 0.90 and 0.90; Simmler 2, 0.87 and 0.90; Simmler 3, 0.94 and 0.92). **(C)** Event F1 on held-out animals for models trained on equal numbers of twitches randomly sampled from each of the seven datasets (2, 5, 10, 20, 40 or 80 per dataset; 14 to 560 in total; Methods). One model per training size was trained in each of the five cross-validation folds of Fig. 1B (30 models) using the released training settings and evaluated on that fold’s held-out animals. Coloured lines with points show each dataset’s held-out animals (point fill distinguishes same-lab datasets); the black line shows all datasets pooled, with the grey band indicating the range across folds. “All” denotes the Fig. 1C models, trained on every twitch of the training animals (1,898 to 2,311 per fold). Pooled across all datasets, F1 is 0.59 with 35 twitches, 0.72 with 70, 0.84 with 140, 0.92 with 560 and 0.92 with all twitches. In A, each model was evaluated at a single threshold selected on the held-out animals of the other folds among models of the same training size and dataset. In C, each model was evaluated at one threshold selected on the held-out animals of the other four folds (across same-size models).

**Fig. S3.**
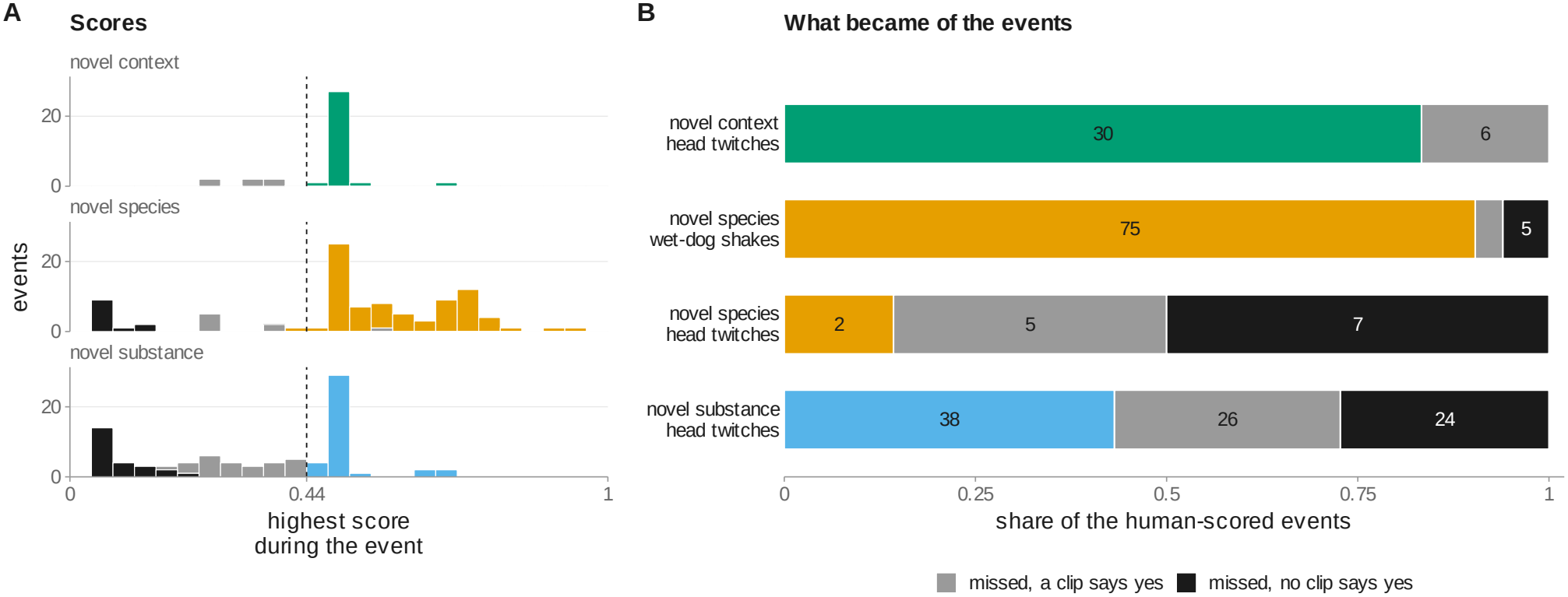
Event-by-event scores and detection outcomes for TwitchNet on video unlike its training data. Human-scored events from the three sources of Fig. 2C; colours indicate sources. **(A)** Distribution of the peak frame score assigned by TwitchNet during each human-scored event, plotted on common score and count axes (bin width 0.04; the dashed line at an edge between bins marks the 0.44 threshold). Bars are coloured as in B. In the novel context, the 6 missed twitches have peak scores of 0.27 to 0.37. In the novel species, peak scores are 0.43 to 0.92 for the 75 detected wet-dog shakes, 0.05 to 0.39 for the 8 missed wet-dog shakes, 0.50 and 0.57 for the 2 detected head twitches, and 0.05 to 0.57 for the 12 missed head twitches. One detected wet-dog shake peaks at 0.43, matched without overlap because its midpoint lies within 5 frames of a detection midpoint (Methods). One missed head twitch peaks at 0.57 because a single detection spans two consecutive head twitches and can match only one. In the novel substance, the 50 missed twitches have peak scores below the 0.44 threshold. **(B)** Detection outcomes of human-scored events by source and event class. Coloured bars indicate events detected at the 0.44 threshold. Grey bars indicate missed events for which at least one overlapping 16-frame clip received a score of 0.5 or higher (the model evaluates one clip every 4 frames and averages the 4 overlapping clips per frame, so a single high-scoring clip leaves the frame score below 0.44). Black bars indicate missed events with no overlapping clip reaching 0.5. Numbers inside bars give event counts. Novel context: 30 of 36 twitches detected, 6 grey. Novel species: 75 of 83 wet-dog shakes detected, 3 grey, 5 black; 2 of 14 head twitches detected, 5 grey, 7 black. Novel substance: 38 of 88 twitches detected, 26 grey, 24 black.

**Fig. S4.**
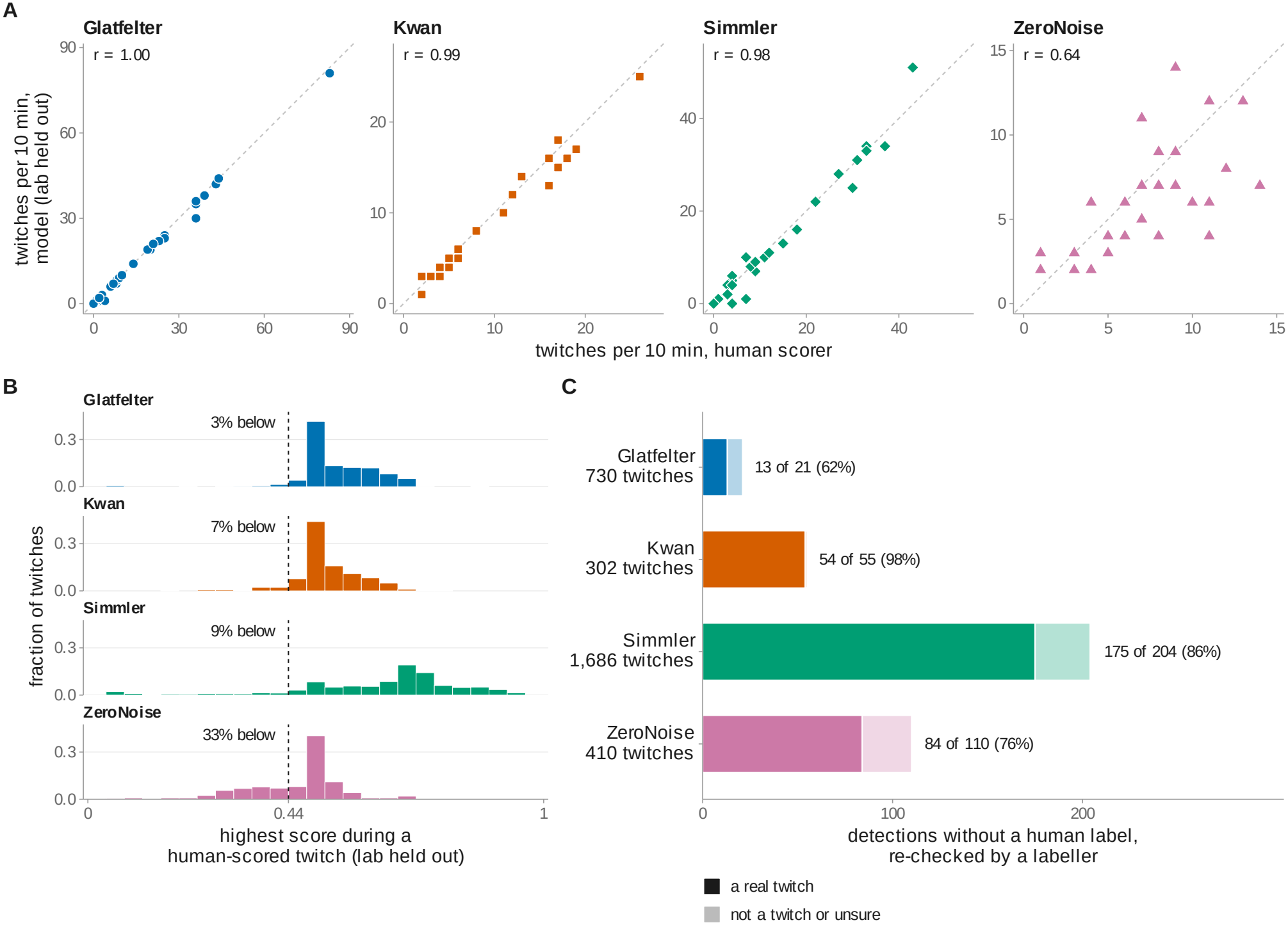
Held-out lab evaluation: twitch counts, score distributions and annotation audit. The models in (A, B) follow the recipe of TwitchNet (V-JEPA 2.1) and are evaluated at its default detection threshold of 0.44. The test set comprises 119 videos with 3,128 human-scored twitches (Glatfelter, 30 videos; Kwan, 36; Simmler, 15; ZeroNoise, 38). **(A)** Model-detected versus human-scored twitches per 10 minutes with the lab held out, where every recording was scored by the model that never saw its lab. Each point represents one of the 116 randomly drawn 10-minute windows (29 per lab from 102 recordings; consecutive 10-minute spans from the start of each recording, excluding incomplete windows) shown in Fig. 1E, F. The dashed line indicates equal counts; r is the Pearson correlation coefficient. **(B)** Distribution of the peak frame score assigned by the held-out-lab model during each human-scored twitch. The dashed line marks the 0.44 detection threshold, and the percentage indicates the share of human-scored twitches that remain below this threshold and are missed. **(C)** First-round human review of 390 model detections that lacked an initial human annotation, excluding detections in unscored video segments or present in the recording lab’s score sheet (further rounds in Methods). Dark shading indicates detections confirmed as genuine head twitches; light shading indicates false positives or uncertain events. Fractions and percentages report confirmed twitches out of all reviewed detections, and numbers under each lab name give the total number of human-scored twitches (including confirmed detections) in that lab’s videos. This audit characterises the completeness of the initial human annotations rather than the precision of TwitchNet.

**Table S1.** Animals, substances and recordings. Rows above the rule list the seven datasets of the 119-video corpus; rows below the rule list the five additional recordings. Minutes scored per video are given as the range across the videos of a dataset. In Simmler 2, three of the mice given psilocybin were pretreated with a serotonin receptor antagonist. In Ott, the 97 scored events across the two rat videos comprise 83 wet-dog shakes and 14 head twitches, counted together. F, female; M, male; s.c., subcutaneous injection; i.p., intraperitoneal injection; oral, voluntary oral intake.

| Dataset | Animals | Age | Substance<br>(dose in mg/kg) | Route | Frames per s | Videos | Minutes per video | Head twitches |
|---|---|---|---|---|---|---|---|---|
| Glatfelter 1 | 10 C57BL/6J mice<br>6 F, 4 M | 2–5 months | DOI (1), DOPR (1), LSD (0.1), psilocybin (1), control | s.c. | 120 | 10 | 10 | 333 |
| Glatfelter 2 | 10 C57BL/6J mice<br>5 F, 5 M | 2–5 months | DOI (1), LSD (0.1), psilocybin (1), control | s.c. | 119.88 | 20 | 8–18 | 397 |
| Kwan | 36 C57BL/6J mice<br>18 F, 18 M | 6–10 weeks | psilocybin (0.25, 0.5, 1 or 2), control | i.p. | 180 | 36 | 6–10 | 302 |
| Simmler 1 | 3 C57BL/6JRj mice<br>1 F, 2 M | 12–13 weeks | psilocybin (0.5, 1 or 2) | i.p. | 30 | 3 | 91 | 256 |
| Simmler 2 (open field or cylinder) | 9 C57BL/6JRj mice<br>4 F, 5 M | 11–14 weeks | psilocybin (1),<br>DOI (0.5, 1 or 2) | i.p. | 90 | 9 | 76–91 | 1,257 |
| Simmler 3 (enclosure with bedding) | 3 C57BL/6J mice<br>3 M | 12–13 weeks | psilocybin (0.5, 1 or 2) | i.p. | 60 | 3 | 56–57 | 173 |
| ZeroNoise | 12 C57BL/6J mice<br>12 M | 15–17 weeks (8 mice); 9 weeks (4 mice) | psilocybin (2), control | oral | 30 or 31 | 38 | 15–16 | 410 |
| Simmler,<br>two-chamber box | 1 C57BL/6JRj mouse<br>1 M | 12 weeks | psilocybin (1) | i.p. | 90 | 1 | 20 | 36 |
| Ott | 2 Long-Evans rats<br>1 F, 1 M | 60, 36 weeks | psilocybin (1),<br>25CN-NBOH (0.5) | i.p. | 66, 60 | 2 | 55, 177 | 97 |
| Beyeler | 2 Ai9 × 5HT1A-cre mice<br>1 F, 1 M | 11–12 weeks | 5-MeO-DMT (20) | i.p. | 30, 60 | 2 | 9 | 88 |

**Table S2.** Overview of all TwitchNet training and evaluation experiments. Summary of the training set, test set, number of trained models and detection threshold across the main and supplementary figures.

| Figure | Trained on | Tested on | Models | Threshold |
|---|---|---|---|---|
| Fig. 1C,E; Supp. Fig. S1A,C,D | Four-lab corpus, lab in training (4/5 of animals per lab per fold) | Held-out 1/5 of animals per lab (5 folds) | 5 | 0.44 (default) |
| Fig. 1D; Fig. 2B; Supp. Figs. S1B,E, S4A,B | Three labs of the corpus (all videos) | Held-out fourth lab | 4 | 0.44 (default) |
| Fig. 2A | 200 twitches from 1 lab, or 67+67+66 across 3 labs (2 draws each) | Each lab excluded from training | 32 | Best F1 on the tested lab (upper bound) |
| Fig. 2C; Supp. Fig. S3 | All 119 videos of the four-lab corpus (TwitchNet, mouse-v2) | Novel context (1 video), novel species (2 rat videos), novel substance (2 Beyeler videos) | 1 | 0.44 (default); Beyeler videos also at the best F1 threshold of the other video |
| Fig. 2D | TwitchNet fine-tuned on 5, 10, 20, 40 or all twitches from 1 Beyeler video (3 draws) | The other Beyeler video (both directions) | 23 | Best F1 on the model’s fine-tuning video |
| Supp. Fig. S2A | 14 to 560 twitches from a single dataset (5 folds) | Held-out animals of that same dataset | 124 | Best F1 across the models of the same dataset and size in the other folds |
| Supp. Fig. S2B | Lab-held-out model fine-tuned on 5, 10, 20, 40 or 80 twitches per rig of the held-out lab (5 folds) | Held-out animals of that lab | 100 | Best F1 on the model’s fine-tuning video(s) |
| Supp. Fig. S2C | 2, 5, 10, 20, 40 or 80 twitches per dataset (14–560 total; 5 folds); “all” shows the 5 models of Fig. 1C (1,898–2,311 per fold) | Held-out 1/5 of animals per lab | 30 | Best F1 on the other 4 folds |

## Bibliography

1. Shelby A. McGriff et al. Psychedelic-like effects induced by 2,5-dimethoxy-4-iodoamphetamine, lysergic acid diethylamide, and psilocybin in male and female C57BL/6J mice. Psychopharmacology, 242(10):2249–2260, 2025. doi: 10.1007/s00213-025-06795-x.

2. Alicja Zakrzewska-Sito et al. Spontaneous head twitches in aged rats: behavioral and molecular study. Psychopharmacology, 239(12):3847–3857, 2022. doi: 10.1007/s00213-022-06253-y.

3. Clint E. Canal and Drake Morgan. Head-twitch response in rodents induced by the hallucinogen 2,5-dimethoxy-4-iodoamphetamine: a comprehensive history, a re-evaluation of mechanisms, and its utility as a model. Drug Testing and Analysis, 4(7-8):556–576, 2012. doi: 10.1002/dta.1333.

4. Adam L. Halberstadt, Muhammad Chatha, Adam K. Klein, Jason Wallach, and Simon D. Brandt. Correlation between the potency of hallucinogens in the mouse head-twitch response assay and their behavioral and subjective effects in other species. Neuropharmacology, 167:107933, 2020. doi: 10.1016/j.neuropharm.2019.107933.

5. Jason Wallach et al. Identification of 5-HT2A receptor signaling pathways associated with psychedelic potential. Nature Communications, 14:8221, 2023. doi: 10.1038/s41467-023-44016-1.

6. Vern Lewis et al. A non-hallucinogenic LSD analog with therapeutic potential for mood disorders. Cell Reports, 42(3):112203, 2023. doi: 10.1016/j.celrep.2023.112203.

7. Muad Y. Abd El Hay, Ana Cukić, Marieke L. Schölvinck, and Martha N. Havenith. Animal models in psychedelic research – Tripping over translation. Translational Psychiatry, 16: 659, 2026. doi: 10.1038/s41398-026-04589-z.

8. Adam L. Halberstadt and Mark A. Geyer. Characterization of the head-twitch response induced by hallucinogens in mice: Detection of the behavior based on the dynamics of head movement. Psychopharmacology, 227(4):727–739, 2013. doi: 10.1007/s00213-013-3006-z.

9. Mario de la Fuente Revenga, Hiba Z. Vohra, and Javier González-Maeso. Automated quantification of head-twitch response in mice via ear tag reporter coupled with biphasic detection. Journal of Neuroscience Methods, 334:108595, 2020. doi: 10.1016/j.jneumeth.2020.108595.

10. Mario de la Fuente Revenga et al. Fully automated head-twitch detection system for the study of 5-HT2A receptor pharmacology in vivo. Scientific Reports, 9(1), 2019. doi: 10.1038/s41598-019-49913-4.

11. Adam L. Halberstadt. Automated detection of the head-twitch response using wavelet scalograms and a deep convolutional neural network. Scientific Reports, 10(1), 2020. doi: 10.1038/s41598-020-65264-x.

12. Grant C. Glatfelter, Michael R. Chojnacki, Shelby A. McGriff, Tianpeng Wang, and Michael H. Baumann. Automated Computer Software Assessment of 5-Hydroxytryptamine 2A Receptor-Mediated Head Twitch Responses from Video Recordings of Mice. ACS Pharmacology & Translational Science, 5(5):321–330, 2022. doi: 10.1021/acsptsci.1c00237.

13. Alexander Mathis et al. DeepLabCut: markerless pose estimation of user-defined body parts with deep learning. Nature Neuroscience, 21(9):1281–1289, 2018. doi: 10.1038/s41593-018-0209-y.

14. Nastacia L. Goodwin et al. Simple Behavioral Analysis (SimBA) as a platform for explainable machine learning in behavioral neuroscience. Nature Neuroscience, 27(7):1411–1424, 2024. doi: 10.1038/s41593-024-01649-9.

15. Ewelina Cyrano and Piotr Popik. Assessing the effects of 5-HT2A and 5-HT5A receptor antagonists on DOI-induced head-twitch response in male rats using marker-less deep learning algorithms. Pharmacological Reports, 77(1):135–144, 2024. doi: 10.1007/s43440-024-00679-1.

16. Alexander D. Maitland et al. Rapid, Open-Source, and Automated Quantification of the Head Twitch Response in C57BL/6J Mice Using DeepLabCut and Simple Behavioral Analysis. ACS Pharmacology & Translational Science, 8(8):2694–2709, 2025. doi: 10.1021/acsptsci.5c00305.

17. Lorenzo Mur-Labadia et al. V-JEPA 2.1: Unlocking Dense Features in Video Self-Supervised Learning. Preprint at 2603.14482, 2026.

18. Ling-Xiao Shao et al. Psilocybin induces rapid and persistent growth of dendritic spines in frontal cortex in vivo. Neuron, 109(16):2535–2544.e4, 2021. doi: 10.1016/j.neuron.2021.06.008.

19. Xingyi Zhou, Dequan Wang, and Philipp Krähenbühl. Objects as Points. Preprint at 1904.07850, 2019.

20. Andrew Howard et al. Searching for MobileNetV3. In 2019 IEEE/CVF International Conference on Computer Vision (ICCV), pages 1314–1324. IEEE, 2019. doi: 10.1109/iccv.2019.00140.

21. ONNX Runtime developers. ONNX Runtime. https://onnxruntime.ai/, 2021.

22. Shaokai Ye et al. SuperAnimal pretrained pose estimation models for behavioral analysis. Nature Communications, 15:5165, 2024. doi: 10.1038/s41467-024-48792-2.

23. Mido Assran et al. V-JEPA 2: Self-Supervised Video Models Enable Understanding, Prediction and Planning. Preprint at 2506.09985, 2025.

24. Peter Skovorodnikov et al. FERAL: a supervised video-understanding system for direct video-to-behavior mapping. bioRxiv, 2025. doi: 10.1101/2025.11.16.688666.

25. Samuel G. Muller and Frank Hutter. TrivialAugment: Tuning-free Yet State-of-the-Art Data Augmentation. In 2021 IEEE/CVF International Conference on Computer Vision (ICCV), pages 754–762. IEEE, 2021. doi: 10.1109/iccv48922.2021.00081.

26. Hongyi Zhang, Moustapha Cisse, Yann N. Dauphin, and David Lopez-Paz. mixup: Beyond Empirical Risk Minimization. Preprint at 1710.09412, 2017.

27. Christian Szegedy, Vincent Vanhoucke, Sergey Ioffe, Jon Shlens, and Zbigniew Wojna. Rethinking the Inception Architecture for Computer Vision. In 2016 IEEE Conference on Computer Vision and Pattern Recognition (CVPR), pages 2818–2826. IEEE, 2016. doi: 10.1109/cvpr.2016.308.

28. Ilya Loshchilov and Frank Hutter. Decoupled Weight Decay Regularization. Preprint at 1711.05101, 2017.

29. Dan Biderman et al. Lightning Pose: improved animal pose estimation via semi-supervised learning, Bayesian ensembling and cloud-native open-source tools. Nature Methods, 21(7): 1316–1328, 2024. doi: 10.1038/s41592-024-02319-1.

30. Hang Yu et al. AP-10K: A Benchmark for Animal Pose Estimation in the Wild. Preprint at 2108.12617, 2021.

31. F. Pedregosa et al. Scikit-learn: Machine Learning in Python. Journal of Machine Learning Research, 12:2825–2830, 2011.

32. Olivier Friard and Marco Gamba. BORIS: a free, versatile open-source event-logging software for video/audio coding and live observations. Methods in Ecology and Evolution, 7 (11):1325–1330, 2016. doi: 10.1111/2041-210x.12584.

33. Adam Paszke et al. PyTorch: An Imperative Style, High-Performance Deep Learning Library. Preprint at 1912.01703, 2019.

34. Hadley Wickham. ggplot2. Springer International Publishing, 2016. doi: 10.1007/978-3-319-24277-4.

